# Multi-omics analysis of floral volatile biosynthesis and emission in *Camellia lutchuensis* reveal a *Linalool Synthase* driving scent formation

**DOI:** 10.64898/2026.12.06.771767

**Authors:** Caixia Wang, Yujie Zhu, Haochu Wang, Jianrong Zhou, Xiaoping Wang, Hengfu Yin

## Abstract

*Camellia lutchuensis* is a highly aromatic species within the genus *Camellia* with significant breeding potential for floral scent enhancement. Yet, the biosynthesis, emission and regulation of its floral volatiles remain largely unexplored. Here, we characterized the epidermal morphology of floral organs and identified diverse secretory cellular structures, including specialized stomata, intercellular cavities, and distinctive epidermal structures, in petals, the primary organ responsible for scent biosynthesis and emission. Volatile profiling across five floral developmental stages identified 212 volatile compounds dominated by monoterpenes, esters and alkanes, whose diversity and abundance were closely associated with sensory perception. We found that linalool is the most abundant volatile. Transcriptomic profiling across eight tissues revealed that genes preferentially expressed in petals were enriched in monoterpenoid biosynthesis pathways. We further identified a key linalool synthase gene, *ClLIS1*, which localizes to chloroplasts and is predominantly expressed in petals. Functional characterization via transient and stable expression in tobacco validated that *ClLIS1* enhances the production of linalool and other monoterpenes, demonstrating its prominent role in floral scent formation. This work provides fundamental insights into the mechanisms of floral scent biosynthesis and emission, offering a valuable genetic resource for the breeding of fragrant *Camellia* cultivars.

## 1 Introduction

Plants synthesize and emit a diverse array of aromatic volatiles from their flowers, leaves, stems, roots, and fruits (Chen and Liao, 2025; Dudareva et al., 2006). Flowers often release the greatest quantity and compositional diversity of these volatile constituents (Dudareva et al., 2004; Muhlemann et al., 2014). As a key phenotypic trait of angiosperms, floral scent mediates plant chemical communication, recruits pollinators, and defends floral tissues against pathogens, parasites, and herbivores (Bouwmeester et al., 2019; Schiestl, 2015; Whitehead and Peakall, 2009). Beyond ecological roles, floral scent is also a core quality trait for economically important plant species. It elicits pleasant olfactory perceptions and has long captivated human interest. Plant-derived floral resources characterized by distinct scent profiles are widely exploited in industries such as perfumery, cosmetics, food, beverage, pharmaceuticals, and wellness (Calo et al., 2015; Li et al., 2024; Prosche and Stappen, 2024). In ornamental horticulture, floral scent, alongside flower morphology and color, represents an important commercial attribute that strongly shapes consumer preferences and confers premium market value of floricultural products (Chen et al., 2025a; Ma et al., 2025; Wei et al., 2026).

Floral scent is a complex mixture of lipophilic, low-molecular-weight volatiles, generally ranging from 100 to 250 Da and possessing relatively low boiling points. To date, over 2,000 floral volatiles have been identified across approximately 1000 plant species (Dunkel et al., 2009; Knudsen et al., 2006). These compounds are conventionally classified based on their biosynthetic origins, with terpenoids, phenylpropanoids/benzenoids, fatty acid derivatives, and amino acids being the most represented classes (Chen and Liao, 2025; Dötterl and Gershenzon, 2023). Terpenoids constitute the largest and most structurally diverse group; typical compounds such as linalool, geraniol, and farnesene serve as key contributors to the characteristic olfactory profiles of numerous flowering plants (Zhang et al., 2023a; Zhang et al., 2025). The phenylpropanoid/benzenoid class originates from the shikimate pathway and includes volatiles (e.g., benzaldehyde, methyl benzoate, eugenol) that confer sweet and spicy floral notes (Mostafa et al., 2022). Floral scent is highly variable among species, and the unique scent signature of a species is jointly shaped by the composition as well as the absolute and relative abundances of individual scent compounds.

Early studies documented diffuse volatile emission from the floral epidermis. Subsequent work has demonstrated that specialized secretory structures of floral organs, often composed of epidermal cells or formed through epidermal cell specialization, also play essential roles in floral volatile emission (Effmert et al., 2006; Chen et al., 2025b). For example, osmophores are floral scent glands comprising uniform layers of epidermal or subepidermal secretory cells; they commonly occur in floral organs of orchids and Araceae with distinct morphology and specific localization (Pridgeon and Stern, 1983; Weryszko-Chmielewska and Stpiczynska, 1995). Unlike osmophores, glandular trichomes, such as those on lavender flowers, are epidermal outgrowths that synthesize, store and emit floral volatiles (Zhang et al., 2023b). Secretory cavities consist of secretory epithelia surrounding a central lumen that accumulates and releases floral volatiles, as exemplified by the large cavities at the base of the wing petals in *Crotalaria paulina* (Rodrigues and Gomes, 2026). Additionally, floral stomata serve as alternative emission pathways for volatiles, as documented in *Polianthes tuberosa* (Maiti and Mitra, 2017). The morphology, density, and spatial distribution of these secretory structures collectively modulate the total emission level and temporal patterns of floral volatile release. Petals are generally regarded as the primary site for the biosynthesis and emission of volatiles, thereby shaping the overall floral scent profile. In contrast, stamens, pistils, and sepals may contribute secondarily to scent emission or serve as the predominant or exclusive source of specific volatile constituents (Effmert et al., 2006).

Terpenoids are predominantly represented by monoterpenes and sesquiterpenes, which serve as the principal contributors to floral scent profiles. Linalool, an acyclic monoterpene featuring a characteristic mellow sweet odor, is a key volatile implicated in the characteristic fragrance of numerous ornamental species (Zhang et al., 2023a). Terpenoids originate from two compartmentally separated isoprenoid biosynthetic pathways: the cytosolic mevalonic acid (MVA) pathway for sesquiterpene production, and the plastidial methylerythritol phosphate (MEP) pathway primarily yields monoterpenes and diterpenes (McGarvey and Croteau, 1995; Lopez Gordillo et al., 2026). Both pathways converge on the production of the universal C isoprenoid precursors—isopentenyl diphosphate (IPP) and its isomer dimethylallyl diphosphate (DMAPP). Terpene synthases (TPSs) catalyze the committed step in terpene biosynthesis, converting prenyl diphosphate substrates into a wide array of carbon skeletons that define structural diversity (Chen et al., 2011; Pichersky, 2023). Within the TPS gene family, linalool synthase (LIS) specifically catalyzes the conversion of geranyl diphosphate (GPP) to (R)-(–)- or (S)-(+)-linalool, two stereoisomers of this widespread monoterpene (Cseke et al., 1998; Dudareva et al., 1996). The spatiotemporal expression of TPS genes largely determines the abundance and temporal patterns of terpene emission in floral tissues, thereby shaping the olfactory profile and horticultural value of flowering plants.

Camellia is renowned woody ornamental native to East Asia with significant cultural, horticultural and economic value, widely cultivated in temperate and subtropical regions. Recognized as one of China’s ten classic traditional flowers, camellia has long attracted scholarly attention owing to its elegant floral morphology and diverse corolla coloration (Fan et al., 2026; Huang et al., 2026). As a desirable trait, floral scent can further enhance ornamental value and has increasingly drawn interest for breeding applications. Within the genus *Camellia*, several species in section *Theopsis* produce intense floral scent and have been exploited as parents to breed aromatic camellia cultivars (Fan et al., 2019). Among them, *C. lutchuensis* emits the strongest floral scent and possesses significant breeding potential for floral scent enhancement. Although it has served as a key breeding parent for aromatic camellia since the 1960s, yielding aromatic cultivars, only a limited number of studies have thus far characterized its floral volatile constituents (Fan et al., 2019; Oyama Okubo et al., 2007, 2009; Zhang et al., 2024). The biosynthesis, emission, and regulation of its floral scent volatiles remain largely unknown. Understanding the floral scent of *C. lutchuensis* is crucial not only for accelerating the breeding of aromatic camellia cultivars but also for unlocking its potential in industries such as perfumery and cosmetics.

Here, we systematically monitored floral bud development and assessed floral scent intensity via sensory evaluation in *C. lutchuensis*. We performed comprehensive volatile profiling across five floral developmental stages to identify key floral scent contributors. Scanning electron microscopy (SEM) was used to identify the epidermal structures underlying volatile emission in floral organs. Organ-specific transcriptome sequencing was conducted to uncover the transcriptional regulation of scent biosynthesis. We further isolated and characterized *ClLIS1*, a linalool synthase gene. Transient and stable expression assays in tobacco confirmed its role in synthesizing linalool, the key floral scent contributor of *C. lutchuensis*. These findings provide fundamental insights into the mechanisms of floral scent biosynthesis and emission in *C. lutchuensis*, offering a valuable genetic resource for the breeding of fragrant camellia cultivars.

## 2 Materials and methods

### 2.1 Plant materials

The *C. lutchuensis* plants utilized in this study are reserved in the Camellia Germplasm Resource Garden of the Research Institute of Subtropical Forestry in Hangzhou, China under natural conditions. The floral and leaf samples were collected used for volatile and gene expression analyses. Branches bearing leaf buds, leaves, and stage-specific floral tissues were excised, placed in water-filled glass vials, and immediately transported to the laboratory. The tobacco (*Nicotiana benthamiana*) plants used for this study were cultivated in a growth chamber with a 16-hour photoperiod (100-120 µmol m ² s ¹) and a day/night temperature cycle of 22°C/18°C.

### 2.2 Floral developmental staging and scent sensory assessment

The floral development of *C. lutchuensis* was observed and divided into representative stages based on morphological traits. Vigorous shoots of three trees with uniform growth were selected and labeled for sampling. Morphological changes in the flower buds and floral organs were observed and recorded at weekly intervals. A vernier caliper was used to measure the length and width of floral buds. For each measurement, at least 20 flower buds were recorded.

Ten non-trained panelists with normal olfactory function were recruited to establish a sensory evaluation panel. Floral samples of representative stages were randomly presented to the assessors. A five-level scoring scale (0, 0.5, 1.0, 1.5, 2.0) was used to evaluate scent intensity, with higher scores corresponding to stronger scent. Upon completion of scoring, the consistency and reproducibility of sensory data were assessed to remove outliers, and the average scores were adopted for subsequent analysis.

### 2.3 Floral volatile profiling during flower development

Floral samples collected from five developmental stages (S1–S5) were subjected to volatile compound analysis, with three biological replicates prepared for each stage. Volatile compound analysis was performed via headspace solid-phase microextraction (HS-SPME) combined with gas chromatography-mass spectrometry (GC-MS). For each replicate, five flower buds were weighed (accurate to 0.0001 g) and transferred into a 20 mL screw-thread headspace vial with a silicone septum. A total of 50 μL ethyl decanoate solution (10 μg/mL) was added as the internal standard. The vial was equilibrated at 50 °C for 1 min using the CTC system, followed by shaking for 50 min to facilitate adsorption of volatiles onto the fiber. The fiber was subsequently desorbed in the GC-MS inlet at 250 °C for 5 min.

Chromatographic separation was conducted on a DB-5MS capillary column (60 m × 0.25 mm, 0.25 μm film thickness) with a programmed temperature procedure: initial 50 °C held for 2 min, ramped to 80 °C at 3 °C/min and held for 2 min, then to 180 °C at 5 °C/min and held for 1 min, to 230 °C at 10 °C/min and held for 5 min, to 250 °C at 20 °C/min and held for 3 min, and finally to 280 °C at 40 °C/min and held for 5 min. Split injection was adopted with a split ratio of 5:1, and the inlet temperature was set to 250 °C. High-purity helium (99.999%) was used as carrier gas at a constant flow rate of 1.5 mL/min. The transfer line and ion source were maintained at 250 °C and 230 °C, respectively. Mass spectra were acquired under electron impact ionization at 70 eV, with a scanning mass range of 50–600 m/z.

Volatiles were identified by NIST20 library matching, fragment analysis and relative retention time with reference to published literature based on chromatographic peaks. After impurity elimination, their relative contents and ethyl decanoate equivalents were calculated using peak area normalization. Data were processed with Excel and Origin software.

### 2.4 Scanning electron microscopy (SEM) observation of epidermal cell morphology in floral organs

Floral organs (bracts, sepals, petals, stamens, and carpels) of *C. lutchuensis* were collected, cut into approximately 5 mm × 5 mm fragments, and immediately fixed in 50% FAA (formalin-acetic-alcohol solution) fixative. Specimens were dehydrated in a graded ethanol series, then dried by CO critical-point drying with a K850 critical point dryer. Dried samples were affixed to conductive double-sided adhesive tape and gold-coated with an ion sputtering system. Epidermal microstructures were observed and imaged under a Hitachi S-3400N scanning electron microscope.

### 2.5 Transcriptome sequencing and data analysis

Eight types of vegetative and floral organs were harvested for transcriptome sequencing at early stage of floral development: vegetative leaf buds (LB) and leaves (L), flower buds (FB), bracts (BR), sepals (SE), petals (PE), stamens (ST), and carpels (CA). Total RNA was extracted using the EASYspin Plus Complex Plant RNA Kit (RN5301, Aidlab, Beijing, China) according to the manufacturer’s protocol. RNA concentration and purity were determined using a NanoDrop 2000 spectrophotometer, while RNA integrity was assessed by agarose gel electrophoresis and an Agilent 2100 Bioanalyzer based on RIN values. RNA libraries with three biological replicates were constructed and sequenced by paired-end 150 bp chemistry using the Illumina NovaSeq 6000 sequencing platform.

After quality filtering of raw reads, *de novo* transcriptome assembly was accomplished using Trinity 2.4.0 (Grabherr et al., 2013). The obtained unigenes were annotated against NR, NT, KO, Swiss-Prot, PFAM, GO, and KOG databases, and gene expression abundance was normalized to Fragments Per Kilobase of transcript per Million mapped fragments (FPKM). Differentially expressed genes (DEGs) were screened using the DESeq R package with thresholds of FDR < 0.05 and |log□ (fold change)| > 0.5 (Love et al., 2014). To further explore the biological functions of DEGs, Kyoto Encyclopedia of Genes and Genomes (KEGG) pathway enrichment analysis was conducted. A hypergeometric test was used to detect significantly enriched metabolic and signal transduction pathways, and pathways with a corrected P-value < 0.05 were regarded as significantly enriched, to systematically identify key pathways and functional genes related to floral scent in *C. lutchuensis*.

### 2.6 Gene cloning, expression analysis and subcellular localization of *ClLIS1*

The *ClLIS1* gene was isolated via homologous cloning based on the transcriptome data described above. Floral bud cDNA was used as a template to amplify the coding sequences (CDS) of *ClLIS1*. Total RNA was isolated and reverse-transcribed into first-strand cDNA using the PrimeScript II cDNA synthesis kit (Takara, Dalian, China). Gene-specific primers covering the full-length CDS were designed from the unigene sequences using Primer Premier 5, and the primers are listed in Table S1. The purified PCR products were ligated into cloning vectors and sequenced to confirm the identity of the *ClLIS1* sequence obtained.

Quantitative real-time PCR (qRT-PCR) was performed to characterize the expression pattern of *ClLIS1*. Floral samples of stages from S1 to S5 were respectively dissected into five discrete floral tissues: bract (BR), sepal (SE), petal (PE), stamen (STA), and carpel (CA), and their cDNA were used for qRT-PCR quantification. Three biological replicates and three technical replicates were set up for each sample. Relative expression abundances were quantified via the 2^−ΔΔCT^ method, and *CjGAPDH* served as the endogenous reference gene.

To determine ClLIS1 subcellular localization, the full *ClLIS1* CDS with 20 bp pNC adapters was amplified and purified (Yan et al., 2023). The fragment was inserted into pNC-Cam1304-subC to generate the 35S::*ClLIS1*-GFP construct, with empty 35S::EGFP as the control. Sequence-verified plasmids were transformed into *Agrobacterium tumefaciens* GV3101. Positive colonies were cultured at 28 °C with shaking until OD reached 0.8–1.0. Cells were harvested by centrifugation, resuspended in infiltration buffer containing 100 μM acetosyringone and infiltrated into leaves of 4-week-old *N. benthamiana*. After 48 h of incubation, GFP fluorescence in leaf epidermal cells was observed using a Zeiss LSM990 confocal laser scanning microscope to determine the subcellular distribution of ClLIS1.

### 2.7 Genetic transformation and functional analysis of *ClLIS1* in *N. benthamiana*

Both transient and stable transformation assays in tobacco were performed to characterize the function of *ClLIS1*. For transient expression in *N. benthamiana* leaves, three leaf sample groups were prepared for subsequent GC-MS analyses: leaves infiltrated with 35S::*ClLIS1*-GFP, leaves infiltrated with the empty 35S::EGFP vector, and wild-type (WT) leaves. Stable transformation was achieved using the *Agrobacterium*-mediated leaf disc transformation method in *N. benthamiana* (Forestier et al., 2021). The overexpression vector pNC-1304-mcs35S was constructed. Verified recombinant plasmids were transformed into *A. tumefaciens* GV3101. Leaf discs were subjected to agroinfiltration, followed by co-cultivation, antibiotic sterilization, and selective tissue culture to induce callus growth and adventitious bud regeneration. Rooted transgenic plantlets were acclimatized and transplanted, and PCR screening was conducted to identify positive transgenic lines, which were then used for downstream analyses alongside wild-type controls. Volatile profiling of leaf tissues of transgenic plants was also carried out following the protocol detailed above.

## 3 Results

### 3.1 Floral developmental stages and scent sensory evaluation

To trace the dynamics of floral scent emission throughout flowering, we systematically monitored the floral bud development in *C. lutchuensis*. The developmental process began with fully differentiated buds, proceeded to full bloom, and ended in senescence. Based on morphological characteristics and bud size, floral development was further divided into five representative stages: bud stage (S1), initial emergence stage (S2), semi opening stage (S3), full bloom stage (S4), and senescent stage (S5) (Fig. 1A, B). We found that stages S1∼S3 are marked by rapid petal growth and emergence, while reproductive organs become fully exposed in S4 and S5 (Fig. 1A, B). The full blooming of flower occurred at S4, with maximally expanded petals and exserted stamens and stigma (Fig. 1A, B). At later S5 stage, the flower senescence was accompanied by turgor loss and pigment degradation (Fig. 1A, B). Sensory evaluation revealed a progressive increase of floral scent intensity during floral development, peaking at the semi-opening stage (S3, score = 2.0) (Fig. 1A). Scent feels were then decreased markedly in S4 and became almost undetectable in senescent S5 flowers (Fig. 1A). Taken together, these results indicate that the biosynthesis and emission of floral scent in *C. lutchuensis* is coupled with floral organ growth and development.

**Fig. 1.**
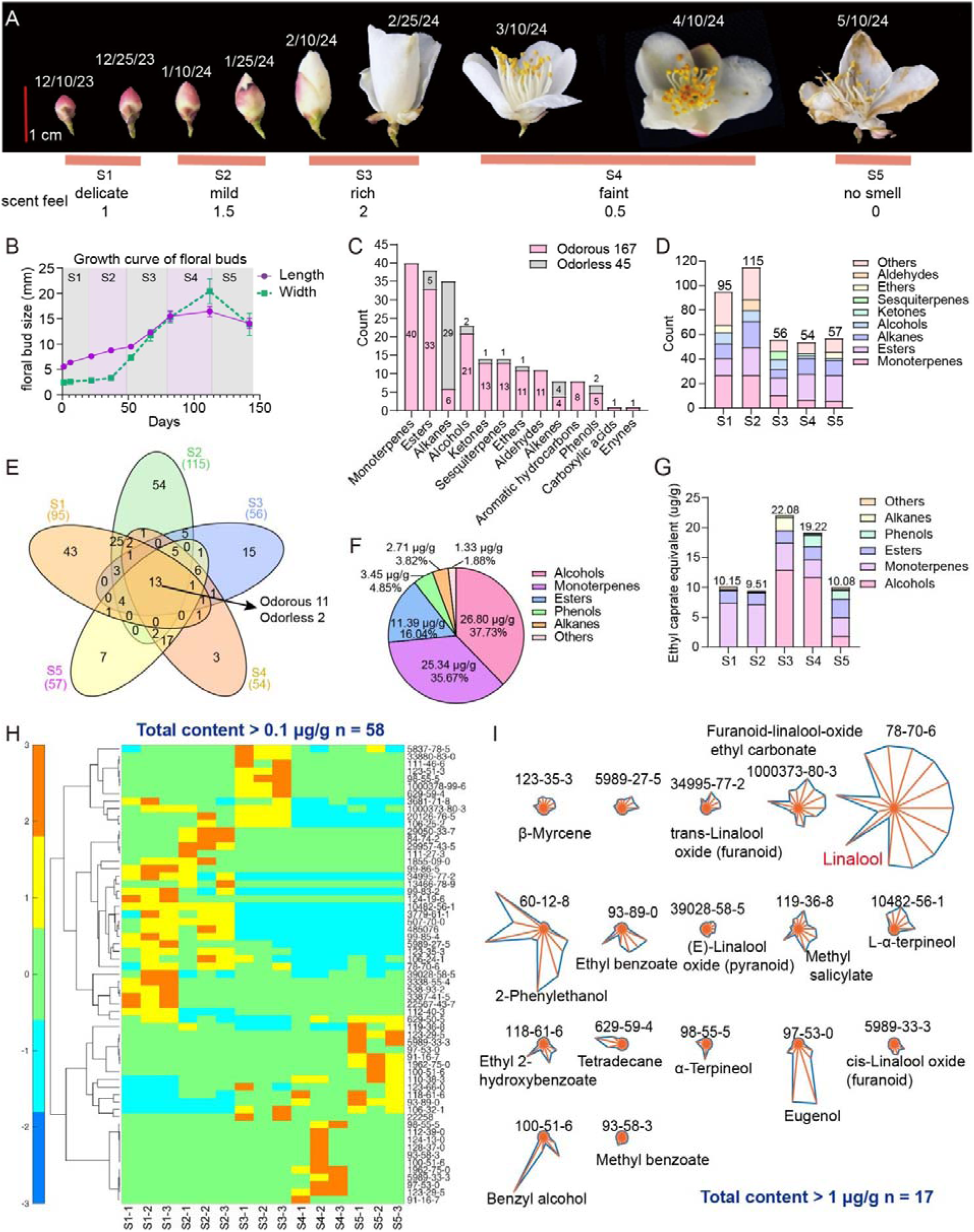
The profiling of volatiles along the floral developmental stages in *C. lutchuensis*. (A) Floral organs at different developmental stages. (B) Sensory evaluation of floral scent across different developmental stages. (C) Metabolite classes of 212 floral volatiles detected across all developmental stages based on their chemical structures, with respective counts for each class and for odorous and odorless volatiles. (D) Counts of metabolite classes at S1–S5 stages. The top five classes are presented, with the rest merged into the ‘other’ group. (E) Venn diagram illustrating floral volatiles emitted at different developmental stages. (F) Content based percentages of metabolite classes across all developmental stages. The top five classes were displayed, with all others combined as the ‘other’ group. (G) Contents of metabolite classes at S1 S5 stages. The top five classes were displayed, with all others combined as the ‘other’ group. (H) Heatmap of 58 volatiles with the total content > 0.1 μg/g. (I) Seventeen volatiles with the total content > 1 μg/g. Floral volatile compounds were collected using HS SPME and quantified by GC MS, with contents expressed as ethyl decanoate equivalents.

### 3.2 Dynamic profiling of volatile reveals linalool is the key floral scent contributor in *C. lutchuensis*

To unravel the metabolic basis of floral scent emission in *C. lutchuensis*, we profiled floral volatile compounds across five developmental stages by HS SPME GC MS. We found that these volatiles comprised a range of chemical compounds, including monoterpenes, esters, alkanes and others (Fig. 1C; Table S2). In total, 212 volatile compounds were identified and classified into 13 chemical groups based on their structural features. Monoterpenes (40 compounds) represented the largest group of volatiles (Fig. 1C). Among all the volatile compounds, 167 possessed odor activity, whereas 45 were odorless (Table S2).

We observed substantial variation in volatile diversity across flower development. Stage S2 had the greatest number of emitted volatiles (115 compounds), followed by S1 (95 compounds, Fig. 1D); by comparison, S3, S4, and S5 released considerably fewer volatiles (Fig. 1D). Of these, 13 volatile metabolites were consistently detected throughout all five stages, including 11 odorous volatiles such as linalool, 2-phenylethanol, furanoid-linalool-oxide ethyl carbonate (Fig. 1E). We analyzed the composition distribution along different developmental stages. We showed that the monoterpenes represented the dominant volatile class at early stages (S1 and S2) (Fig. 1D). Esters gradually increased across developmental stages and became the predominant group from S3 to S5 (Fig. 1D). Notably, sesquiterpenes were exclusively detected at S3, accounting for 12.50% of volatile compounds at this stage (Fig. 1D).

Across all developmental stages, the relative abundance of metabolite classes varied significantly (Fig. 1F). Alcohols (26.80 μg/g, 37.73%) and monoterpenes (25.34 μg/g, 35.67%) dominated the floral volatiles, followed by esters (11.39 μg/g, 16.04%); phenols, alkanes and the “others” group constituted relatively minor fractions of the total volatile content (Fig. 1F). Total volatile content changed markedly throughout floral development, which is consistent with sensory evaluations of scent feesl (Fig. 1G, Table S2). Monoterpenes represented the most abundant volatile class at S1 and S2. Alcohols became the predominant class at S3 and S4, with considerably higher relative abundance than all other metabolite groups. At S5, monoterpenes remained dominant, while esters constituted the second-most enriched class (Fig. 1G).

To identify scent-contributing volatiles, we investigated the stage-specific volatile patterns (Fig. 1H). Monoterpenes including nerol, (−)-terpinen-4-ol, linalool and β-myrcene, dominated stages S1∼S3, while esters and other compound classes exhibited pronounced emission in S4 and S5 (Fig. 1H). The emission levels of single volatiles were further examined to pinpoint the dominant compounds contributing to the floral scent of *C. lutchuensis*. A total of 17 floral volatile compounds (total contents > 1 μg/g) were analyzed (Fig. 1I). The five most abundant metabolites were linalool, 2 phenylethanol, benzyl alcohol, furanoid□linalool□oxide ethyl carbonate, and eugenol (Fig. 1I). Of these, linalool, 2-phenylethanol, and furanoid□linalool□oxide ethyl carbonate were detectable throughout the five developmental stages (Fig. 1I). Given the stage-specific emission patterns and high emission levels, these volatiles potentially serve as critical components shaping the floral scent of *C. lutchuensis*. Particularly, linalool exhibited the highest emission level, and its temporal dynamics aligned with the sensory evaluation results, indicating its dominant contribution to the floral volatile composition of *C. lutchuensis*.

### 3.3 Identification of epidermal structures underlying volatile emission in floral organs of *C. lutchuensis*

To identify the cellular structures responsible for volatile emission, we performed scanning electron microscopy (SEM) analysis on floral organs of *C. lutchuensis* (Fig. 2; Fig. S1). We observed small protuberances at the bract tips (Fig. 2A, C, D); while flattened trichomes were present along the bract margins (Fig. 2B). The epidermal cells of bracts were featured with folded periclinal and anticlinal walls with indistinct cell boundaries (Fig. 2A-F). In addition, abundant stomata were found on the abaxial surface of bracts (Fig. 2G). We further analyzed the sepals which are located between to the bracts and petals (Fig. 2H). Unlike the bracts, the sepal surface is considerably smoother, with clearly demarcated epidermal cells on both adaxial and abaxial sides (Fig. 2I-L). We observed uneven surfaces with several small spur-like structures at the adaxial side of sepals (Fig. 2I). Stomata were present on the abaxial side of the sepals (Fig. 2M).

**Fig. 2.**
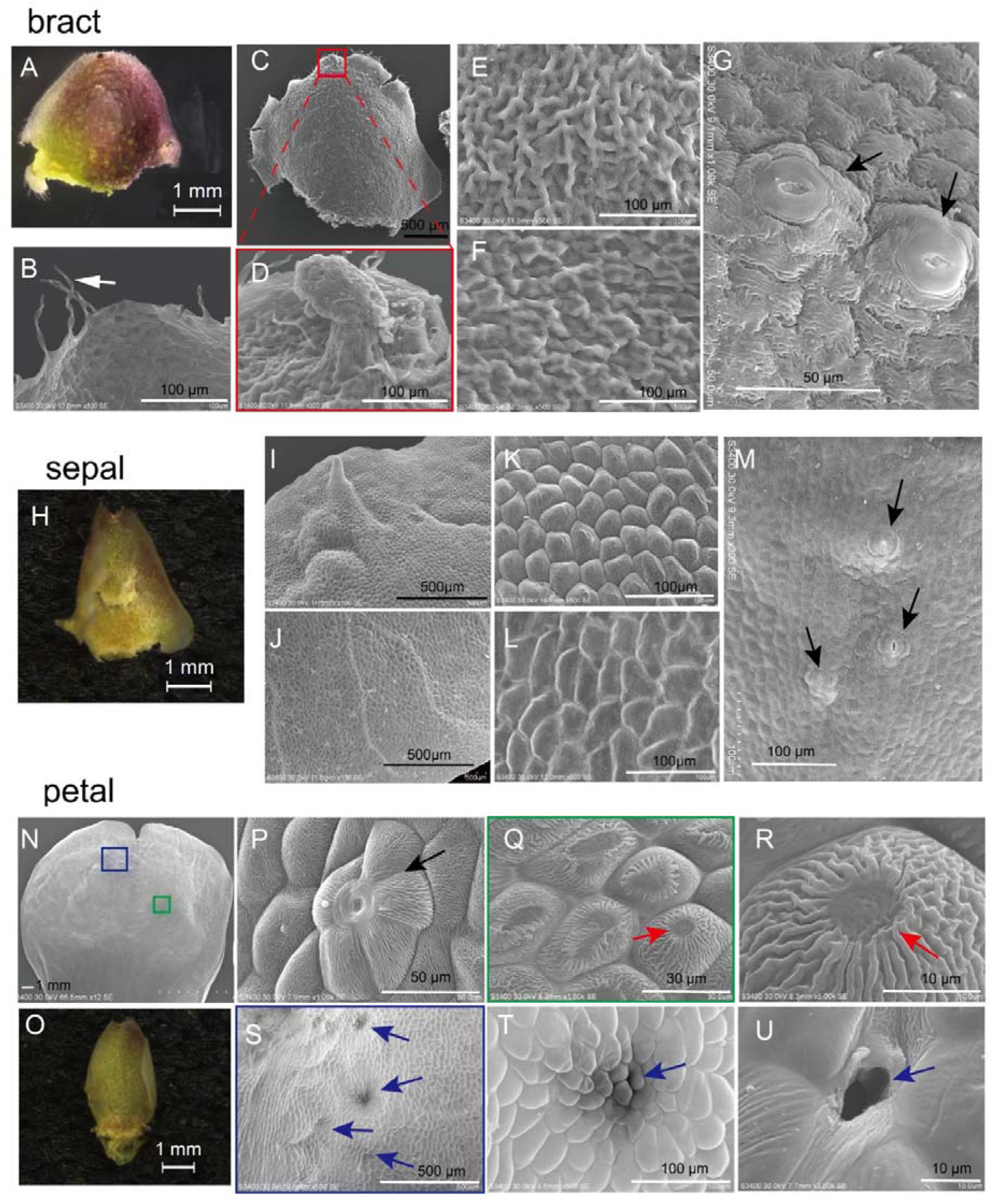
SEM analysis of cellular structures involved in scent emission on floral organs in *C. lutchuensis*. (A–G) Abaxial bract surface. Flattened trichomes are present along the margins (B). Small protuberances are visible at the bract tips (C, D). The epidermal cells exhibit folded periclinal and anticlinal walls with indistinct cell boundaries (A–F). Stomata (black arrows) are found on the abaxial surface (G). (H–M) Sepal surface. The surface is smooth, with clearly demarcated epidermal cells on both adaxial (I and K) and abaxial sides (J and L). Uneven surfaces with several small spur-like structures are visible on the adaxial side (I). Stomata (black arrows) are present on the abaxial side (M). (N–U) Petal surface. Specialized stomatal structures (black arrow) possess five subsidiary cells that surround the guard cells (P). Regions covered by specialized epidermal cells with volcano-like morphologies (red arrows) are present on the adaxial surface (Q, R). Secretory cavities (blue arrows) composed of 2–3 layers of distinctive epidermal cells and form intercellular spaces (S–U).

We found that the petals resemble the sepals in shape but possess several distinctive cellular structures (Fig. 2N, O). We scanned the different areas of petals to identify cellular structures potentially involved in floral volatile emission. We observed unusual stomatal structures on the abaxial petal surface in which five specialized subsidiary cells surround the guard cells, potentially forming a unique scent-emitting structure (Fig. 2P). On the adaxial surface, we also detected regions covered by specialized epidermal cells with volcano-like morphologies (Fig. 2 Q, R). In additon, we observed several secretory cavities-like structrues (Fig. 2S, T); in each cavity structure, 2-3 layers of irregular epidermal cells formed intercellular spaces for volatile release (Fig. 2U). We further examined the reproductive organs (stamen and pistil) for potential scent omission structures at early developmental stages (Fig. S1). In stamens, the anther and filament are distinctive with cell types (Fig. S1 A, B), and the anther surface is protuberant, with typical dehiscence slits for pollen maturation and release (Fig. S1 C). The pistil of *C. lutchuensis* typically has three separate stigmas (Fig. S1 D, E). The tip of stigma has special hook structures and papillae cells (Fig. S1 D, E). The epidermal cells on style and ovary are mostly flat with regular shapes (Fig. S1 F, H). In summary, these epidermal structures, including subcuticular spaces, stomata, and secretory cavities, may contribute to the emission of floral volatiles in *C. lutchuensis*. Given their co occurrence in the petal epidermis, petals are likely to function as the major site of floral volatile emission.

### 3.4 Floral organ transcriptome to track the biosynthesis of essential volatiles

To gain insight into the transcriptional regulation underlying floral scent biosynthesis in *C. lutchuensis*, transcriptome analyses were performed across eight organs (Fig. 3A). A total of 248.81 Gb of raw data were generated, and *de novo* assembly yielded 570,408 transcripts (N50 = 1,649 bp) and 259,215 unigenes (N50 = 1,223 bp) (Fig. 3B; Table S3). The BUSCO assessment indicated transcript completeness exceeding 80% (Fig. 3C), suggesting that the transcriptome was suitable for gene discovery. Sample correlation analysis revealed that most biological replicates exhibited high correlation coefficients; however, four samples showed weak correlation (Fig. 3D) and were excluded from downstream analyses.

**Fig. 3.**
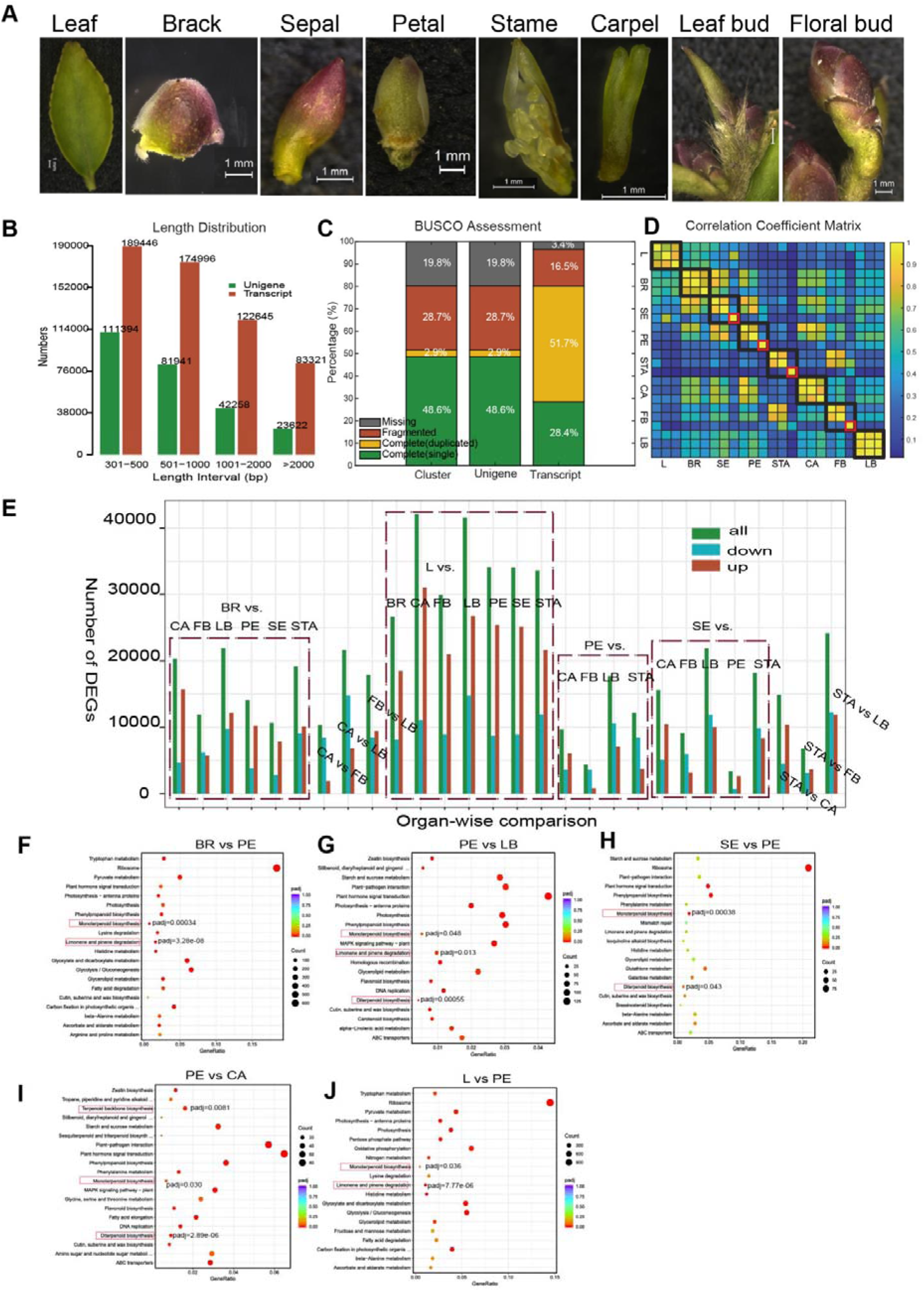
Organ-specific transcriptome analysis to track the biosynthesis of essential volatiles. **(A)** Sampling organs used for transcriptome sequencing: leaf (L), bract (BR), sepal (SE), petal (PE), stamen (STA), carpel (CA), leaf bud (LB), and floral bud (FB). (B) Length distribution of assembled unigenes and transcripts. (C) BUSCO assessment of the completeness of assembled unigenes and transcripts. (D) Pearson correlation coefficient matrix showing pairwise transcriptional correlations among all samples. (E) Numbers of differentially expressed genes (DEGs) identified in pairwise comparisons. (F–J) Top enriched KEGG pathways for DEGs from pairwise comparisons.

We performed organ-wise differential expression gene (DEG) comparisons and found that more DEGs were generally identified when leaves were compared with other floral organs (Fig. 3E). In comparisons against petals, the SE vs PE comparison yielded the least DEGs (3,367), suggesting that the sepals and petals share a largely congruent transcriptional landscape (Fig. 3E). Functional enrichment analyses were performed for the DEGs to further explore their biological functions. KEGG enrichment analysis based on organ-wise comparisons revealed significant enrichment of multiple secondary metabolite biosynthesis pathways. We focused on petal-associated comparisons and found that the terpenoid biosynthesis pathways, including monoterpenoid biosynthesis, limonene and pinene degradation, diterpenoid biosynthesis and terpenoid backbone biosynthesis, were significantly enriched in the comparison groups of BR vs PE, PE vs LB, SE vs PE, PE vs CA and L vs PE (Fig. 3F-J). Combined with the metabolic profiling results, these findings suggest that transcriptional regulation in petals contributes to the biosynthesis of the dominant floral scent constituents in *C. lutchuensis*.

### 3.5 Identification and expression pattern of *ClLIS1* during floral scent biosynthesis

Given that linalool is a dominant floral scent component in *C. lutchuensis*, we characterized linalool synthase (LIS), the key enzyme responsible for linalool biosynthesis. Using known plant LIS sequences as queries, we screened our transcriptome assembly for sequences containing conserved terpene synthase domains. In total, 17 non-redundant unigenes were identified as putative LIS genes (Table S4). Among them, three candidate genes, *ClLIS1* (Cluster-46814.110742), *ClLIS3* (Cluster-46814.108046), and *ClLIS7* (Cluster-46814.103046) showed relatively high expression levels in floral organs (Fig. 4A). We further isolated the full length cDNA of *ClLIS1* from flower buds of *C. lutchuensis* using gene-specific primers. The 2140 bp cDNA contained a 1728 bp intact open reading frame (ORF) were cloned and verified. (Fig. 4B). We performed sequencing alignment analysis using NES/LNS homologs and revealed the conserved DDXXD metal ion binding motif characteristic of terpene synthases (Fig. 4B). Phylogenetic analysis demonstrated that ClLIS1 grouped together with LIS/LNS from *Osmanthus fragrans*, *Antirrhinum majus*, and rose (Fig. 4C). Transient expression of ClLIS1 GFP in *N. benthamiana* leaves showed that ClLIS1 primarily localizes to chloroplasts (Fig. 4D), which is consistent with the subcellular site of monoterpene biosynthesis.

**Fig. 4.**
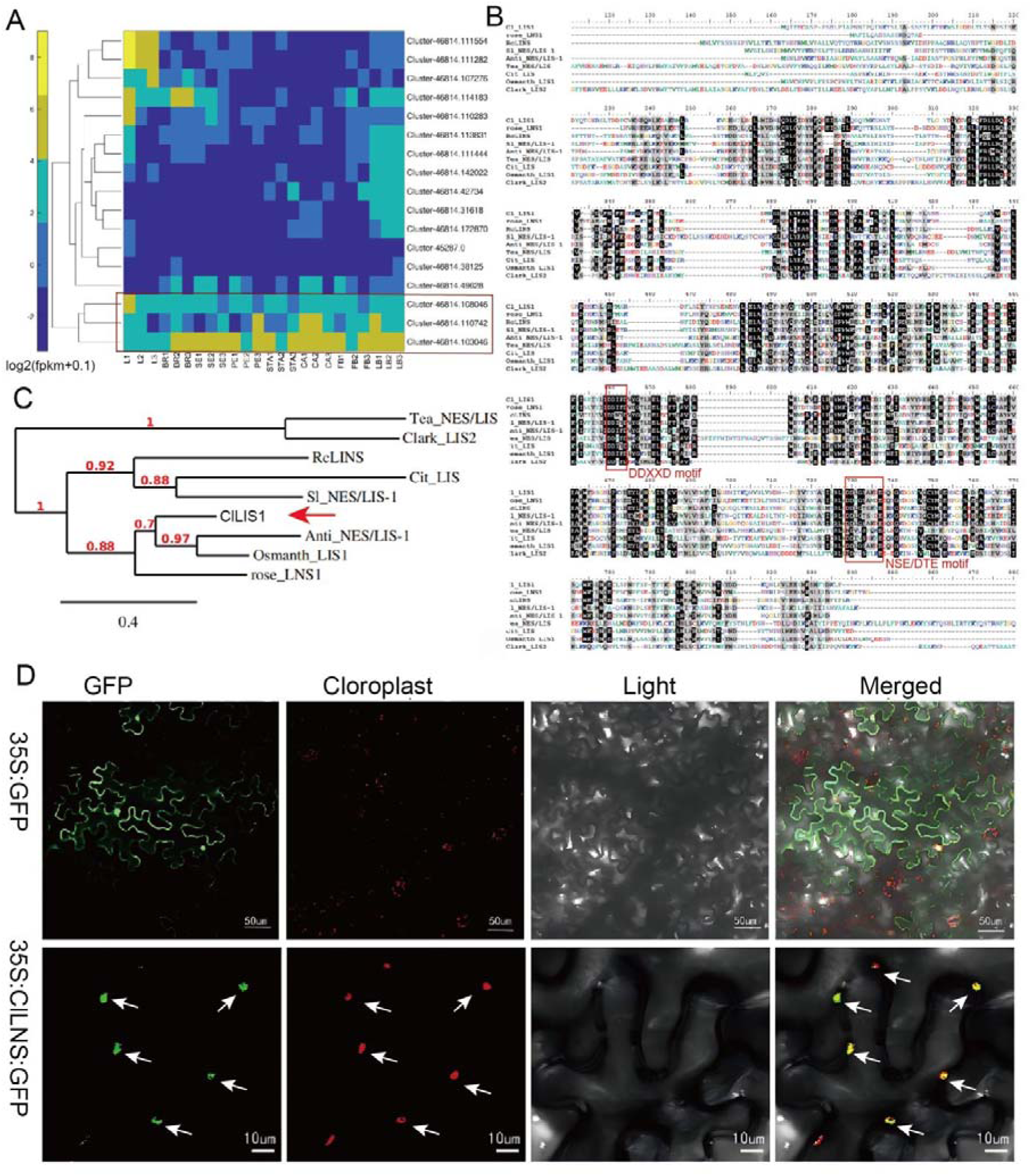
The identification and characterization of *ClLIS1*. (A) Expression heatmap of 17 putative linalool synthase (LIS) genes from transcriptome data. (B) Multiple sequence alignment of ClLIS1 with functionally characterized terpene synthase proteins from other plant species. Conserved DDXXD and NSE/DTE motifs are marked by red boxes. (C) Phylogenetic tree of ClLIS1 (red arrow) and homologous LIS/NES proteins from various plant species. (D) Subcellular localization of *ClLIS1*. White arrows denote chloroplast localized GFP signals.

We performed qRT PCR analysis to dissect the organ specific and temporal expression profiles of *ClLIS1* during the flower development. We showed that *ClLIS1* was predominantly expressed in petals in early floral development stages (Fig. 5). From S1 to S2, *ClLIS1* transcript abundance in petals was significantly higher than that in other floral organs (Fig. 5B, C). Relatively high transcript levels were also detected in sepals at this developmental stage from S3 to S5 (Fig. 5D-F). At stage S5, *ClLIS1* exhibited the highest expression in stamens, and its transcript level in petals was slightly lower than that in stamens (Fig. 5F). This spatiotemporal expression pattern indicates *ClLIS1* acts as a key gene regulating floral scent biosynthesis and emission in *C. lutchuensis*.

**Fig. 5.**
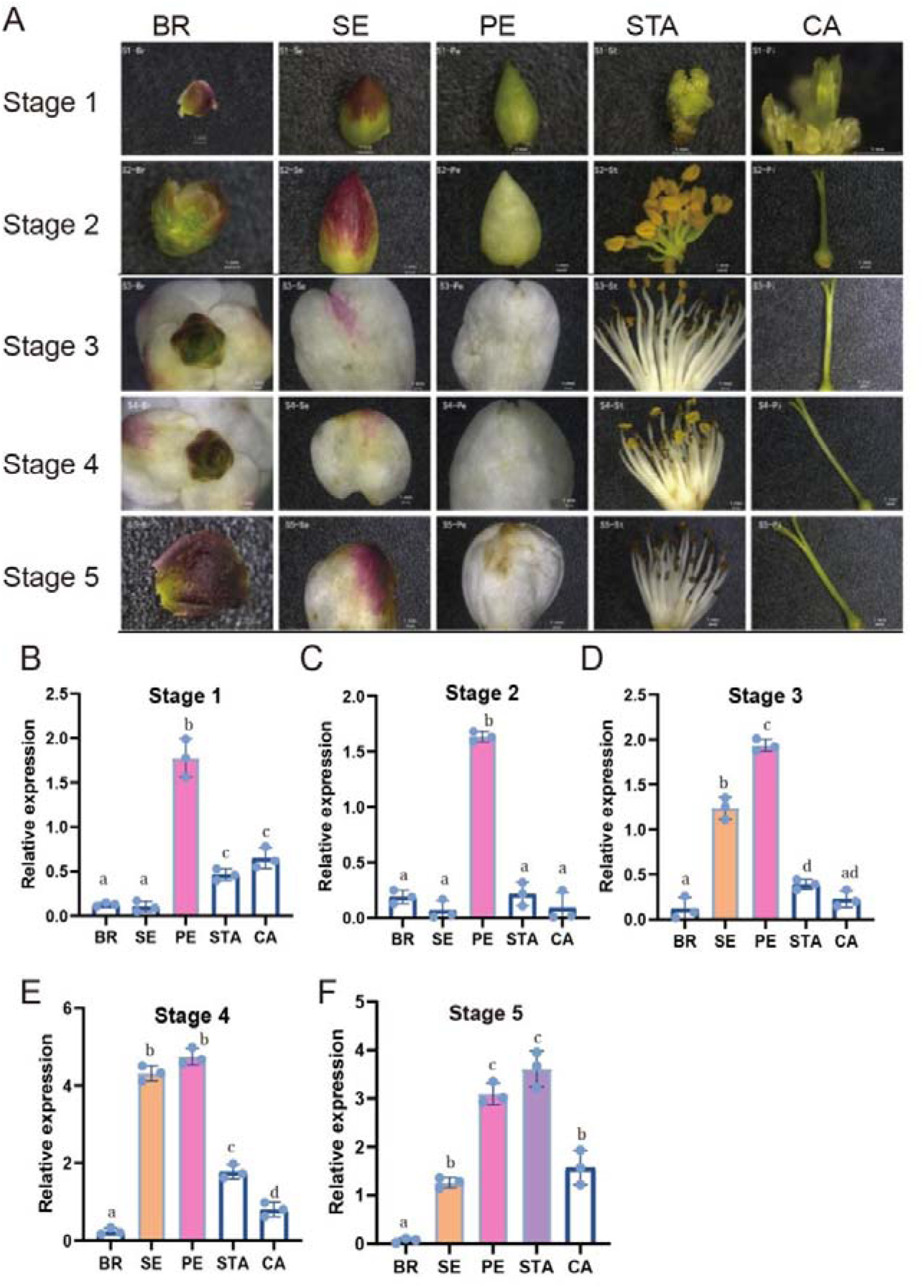
Expression of *ClLIS1* in different floral organs across five developmental stages (S1–S5). (A) The morphological dissection of floral organs at five developmental stages. B, The relative expression of *ClLIS* levels in floral organs. BR, bracts; SE, sepals; PE, petals; STA, stamens; CA, carpels. Different letters indicate significant differences among samples tested by one-way ANOVA followed by Tukey’s HSD test (P < 0.05).

### 3.6 Functional characterization indicates *ClLIS1* is directly involved in linalool biosynthesis

To characterize the function of *ClLIS1*, both transient and stable genetic transformation assays were performed in tobacco. We obtained three independent agroinfiltration replicates of *ClLIS1* in *N. benthamiana* leaves; qRT PCR analysis revealed that *ClLIS1* transcripts were substantially accumulated in infiltrated leaves relative to WT and empty vector control (Fig. 6A). Metabolite profiling identified 49 volatiles with elevated levels (≥ 0.01 μg/g) in the transformed plants compared with WT (Table S5). Among them, several terpenoid-associated compounds were identified, including linalool, trans-β-ionone, α-muurolene, and 2,6,6-trimethyl-1-cyclohexene-1-carboxaldehyde; multiple furan derivatives, such as 2-pentylfuran and cis-/trans-2-(2-pentenyl)furan, were also detected (Table S5). As a typical monoterpene volatile, linalool was exclusively detected in *ClLIS1* transformed plants at an average concentration of 0.012 μg/g (Fig. 6B).

**Fig. 6.**
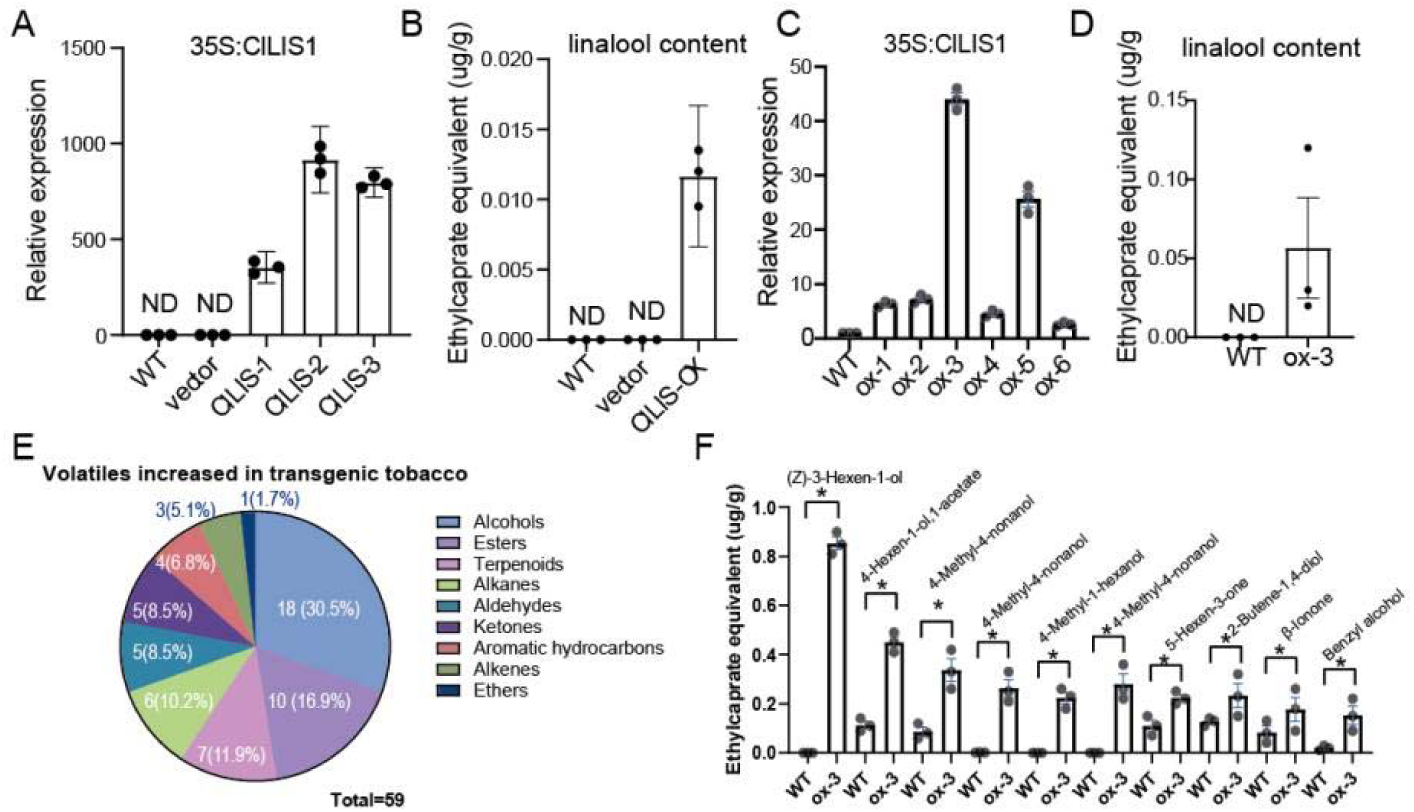
Functional validation of *ClLIS1* in *N. benthamiana*. (A, C) Relative transcript levels of *ClLIS1* in leaves. (B, D) Linalool levels in leaves. (E) Volatiles increased in transformed leaves relative to the wild type. (F) Top 10 elevated volatiles. A and B correspond to leaf-based transient transformation assays. WT: wild-type leaves. vector: leaves infiltrated with empty-vector *Agrobacterium*. ClLIS1-1 to ClLIS1-3: leaves transiently transformed with *Agrobacterium* carrying *ClLIS1*. C–F correspond to stable genetic transformation assays. WT: wild-type leaves. ox-1 to ox-6: leaves from stable transgenic plants overexpressing *ClLIS1*. Stars indicate significant differences tested by a paired student’s t-test (P < 0.05).

We further generated stable trangenic lines in *N. benthamiana* to characterize *ClLIS1* function. qRT PCR analysis showed that *ClLIS1* transcripts were undetectable in WT plants but present in all six positive transgenic lines, among which *ClLIS1*-OX3 displayed the highest expression level (Fig. 6C). Metabolite profiling identified 59 volatiles with increased emission in *ClLIS1*-OX3 line compared with WT, covering alcohols, esters, terpenoids, and other metabolites (Fig. 6E; Table S6). Linalool was only detected in *ClLIS1* OX3 and undetectable in WT (Fig. 6D). We evaluated the top 10 metabolites that were increased in transgenic plant, which predominantly by aliphatic and aromatic volatiles, including hexenyl derivatives, butenes, ionones, and benzyl alcohol (Fig. 6E). These findings indicate that *ClLIS1* mediates linalool biosynthesis, and its overexpression markedly enhances volatiles accumulation in plants.

## 4. Discussion

### 4.1 Distinctive features of the floral scent in *C. lutchuensis*

Floral scent is a key ornamental trait of flowering plants, and its composition and emission dynamics differ widely among species, tissues, and floral developmental stages (Dudareva et al., 2013; Pichersky, 2023). Previous studies have documented substantial chemotypic divergence in floral volatile profiles among ornamental camellias. Distinct floral scent signatures are evident both across species and among cultivars within the same species. For instance, the floral scent intensity of *C. sasanqua* ‘Dongmeigui’ is primarily determined by aldehyde–ketone and alcohol compounds, with acetophenone and *cis*-linalool oxide serving as its key signature volatiles (Wang et al., 2018). By contrast, the floral scent of *C. brevistyla* comprises both monoterpenes and a diverse array of sesquiterpenes, including α-bisabolene and elemol (Hattan et al., 2016). Among *C. japonica* cultivars, floral scent chemistry varies markedly: ‘Kramer’s Supreme’ accumulates high levels of linalool-derived volatiles (Fan et al., 2005), while ‘High Fragrance’ emits a complex blend of terpenes and esters (Chen et al., 2024). Even closely related fragrant species show distinct scent profiles, as illustrated in sect. *Theopsis*, where dominant volatile classes differ appreciably among species (Fan et al., 2019). As a representative member of sect. *Theopsis*, *C. lutchuensis* has attracted repeated floral scent profiling efforts; however, substantial discrepancies persist across published datasets. Wild accessions of *C. lutchuensis* display pronounced intraspecific floral scent polymorphism: certain lines are dominated by benzenoid phenylpropanoid compounds such as 2 phenylethanol, whereas others accumulate higher terpenoid abundances (Oyama Okubo et al., 2007, 2009). Recent studies on *C. lutchuensis* identified alcohols as the predominant volatile compounds emitted from floral organs (Zhang et al., 2024).

In this study, we identified 212 volatile compounds from the floral organs of *C. lutchuensis* using HS-SPME-GC-MS. Among these volatiles, 167 compounds were odor-active, highlighting the substantial olfactory potential of *C. lutchuensis* floral emissions. Eleven odor-active volatiles were consistently detected across all five floral developmental stages, suggesting they may underpin the baseline scent profile of *C. lutchuensis*. We found substantial developmental remodelling of floral volatile profiles in *C. lutchuensis* (Fig. 1), whereby compound diversity and emission abundance exhibited asynchronous patterns. The maximum number of volatile compounds occurred at S2, whereas the maximum total volatile abundance was detected at S3, indicating that the flower first assembles a broad spectrum of volatile constituents in early opening stages and subsequently boosts the biosynthesis of a subset of scent metabolites. Such asynchronous shifts between volatile richness and emission abundance reflect the decoupled developmental control of floral volatile biosynthesis, a phenomenon previously reported on other flowering plants (Dudareva et al., 2013). At the volatile class level, dominant groups also varied across developmental stages, and these shifts were not always consistent between the two analytical approaches based on compound diversity and emission abundance. Monoterpenes dominated at S1–S2, contributing both the greatest number of compounds and the highest emission abundance. Esters were the most diverse class at S3–S5. Alcohols led in quantitative abundance at S3–S4; monoterpenes became most abundant again at S5, with esters second. These findings reveal a time-resolved organization of the floral volatile metabolic network in *C. lutchuensis*. Such stage-specific functional partitioning provides a mechanistic basis for understanding how scent metabolism balances chemical diversity against emission flux. Critically, they demonstrate that stage-resolved sampling is essential to accurately characterize the species-specific floral scent profile.

Consistent with prior studies (Oyama Okubo et al., 2007, 2009), 2 phenylethanol was identified as an abundant and persistent volatile in the present study. However, although linalool was detected in floral tissues of Japanese wild accessions, its atmospheric emission was negligible (Oyama-Okubo et al., 2007, 2009). By contrast, linalool emissions with high abundance were detected in this study. Zhang et al. (2024) reported linalool and 2 phenylethanol as main floral volatiles in *C. lutchuensis*. Likewise, these two compounds ranked among the most abundant floral volatiles and were consistently detected across all five developmental stages in our study. Even so, their temporal developmental dynamics were not fully concordant across the two investigations. In both studies, 2-phenylethanol exhibited a unimodal developmental profile, peaking at the semi-opening stage (S3). By contrast, Zhang et al. (2024) observed linalool peaking at the first stage, followed by a decline and secondary rise, a pattern that differed from our result with the highest abundance occurring at S2. Such inter study discrepancies likely arise from intraspecific genotypic variation within *C. lutchuensis*, as well as methodological differences in sampling design and volatile analytical procedures.

Accumulating evidence has indicated that linalool is the main floral volatile across most *Camellia* species (Gan et al., 2013; Hattan et al., 2016). In this study, linalool was the most abundantly emitted volatile, consistently detected across all five floral developmental stages, and its temporal emission profile closely aligned with the sensory evaluation results. These findings support linalool as the key contributor to the characteristic floral scent of the *C. lutchuensis* accessions analyzed. Other high-abundance volatiles, including 2-phenylethanol, benzyl alcohol, furanoid-linalool-oxide ethyl carbonate, and eugenol, also contribute substantially to the overall scent profile. As aromatic alcohols, 2-phenylethanol and benzyl alcohol impart sweet, floral notes; eugenol contributes spicy nuances. Together, these compounds likely modulate, amplify, or balance linalool’s fresh-sweet character, collectively shaping the species-specific olfactory signature. To quantitatively resolve the relative sensory impact of each volatile, future work should integrate odor threshold determination, odor activity value (OAV) analysis, and sensory reconstitution assays.

### 4.2 Molecular mechanisms underlying the formation of *C. lutchuensis* floral scent

The molecular mechanism underlying floral scent production is complex, as floral volatiles are synthesized through multiple biochemically distinct pathways (Dötterl and Gershenzon, 2023). In this study, a total of 54 terpenoids were identified, of which 40 were classified as monoterpenes and 14 as sesquiterpenes. Among them, linalool exhibited the highest emission abundance among all detected volatiles, and furanoid-linalool-oxide ethyl carbonate ranked fourth. Our organ specific transcriptome analysis provided a global transcriptional resource for dissecting floral scent biosynthesis in *C. lutchuensis* (Fig. 3). KEGG enrichment demonstrated that terpenoid related pathways, including terpenoid backbone biosynthesis and monoterpenoid biosynthesis, were significantly overrepresented in DEG sets derived from comparisons of petals versus leaves and several other floral organs (Fig. 3). In addition, phenylpropanoid/benzenoid-derived compounds, such as alcohols, esters and phenols, also represented main volatile classes. Of these, 2 phenylethanol, benzyl alcohol and eugenol ranked among the top five most abundant emitted compounds. Consistently, the phenylpropanoid biosynthesis pathway was also enriched in our KEGG analysis. This congruence between transcriptomic enrichment and metabolomic profiles strongly suggests that petal-active transcriptional programs orchestrate the biosynthesis of these dominant constituents via distinct metabolic pathways.

TPSs are pivotal enzymes that govern the structural diversity of terpenoid products; among them, LIS specifically catalyzes the formation of the monoterpene linalool (Dudareva et al., 2013). The first functionally characterized *LIS* gene involved in floral scent biosynthesis was isolated from *Clarkia breweri*, an ornamental annual renowned for its intense sweet floral fragrance (Dudareva et al., 1996). *LIS* homologs have since been identified and validated in diverse angiosperms, showing variation in catalytic stereospecificity, tissue-specific expression, and transcriptional regulation (Cseke et al., 1998; Wan et al., 2025). In this study, dynamic volatile profiling identified linalool as the key floral scent contributor in *C. lutchuensis*. Transcriptome analysis uncovered 17 *LIS* genes, three of which exhibited high expression in floral organs, suggesting their potential roles as candidate genes in linalool biosynthesis (Fig. 4A-C). *ClLIS1* was cloned and functionally characterized. Its chloroplast localization and predominant expression in petals support that it participates in monoterpene (linalool) biosynthesis in floral tissues. Transient and stable expression assays in *N. benthamiana* further demonstrated that *ClLIS1* expression leads to linalool accumulation: linalool was detected in the transformed leaves, whereas it was undetectable in wild-type plants (Fig. 6). These results provide direct evidence that *ClLIS1* encodes a functional linalool synthase involved in linalool biosynthesis in planta. Interestingly, overexpression of *ClLIS1* also increased the abundance of many other volatiles including alcohols, esters, and other terpenoids. Similar effects occur upon *TPS* overexpression in heterologous systems (Zhang et al., 2020). This broad metabolic shift may arise from crosstalk between the MEP pathway and other secondary pathways, or from redirected carbon flux as GPP is channelled into linalool synthesis.

Despite these findings, other *LIS* or *TPS* family members, such as *ClLIS3* and *ClLIS7* highly expressed in floral tissues (Fig. 4A), may contribute to the formation of linalool or other terpenoids, and their functions need to be further explored. The biosynthetic origins for other highly emitted volatiles, e.g., 2-phenylethanol and eugenol, which jointly shape the characteristic scent of *C. lutchuensis*, also await systematic characterization. In addition, transcription factors and epigenetic modifications have been documented to participate in floral volatile biosynthesis. For instance, OfWRKY33 directly binds to the promoter of *OfTPS7* and positively regulates linalool formation in *Osmanthus fragrans* flowers (Wan et al., 2025). Rhythmic histone acetylation modulates the oscillatory biosynthesis of floral volatiles in *Petunia hybrida* (Patrick et al., 2024). Dissecting the coordinated regulation of multiple structural genes across distinct floral scent pathways will be necessary to comprehensively unravel the biosynthesis of floral volatiles in *C. lutchuensis*. Therefore, *ClLIS1* should be regarded as a key structural gene for linalool biosynthesis, while the complete floral scent regulatory network in *C. lutchuensis* remains to be elucidated.

### 4.3 Petals and their specialized epidermal structures are likely the primary emission sites

Previous studies have demonstrated that specialized secretory structures, such as osmophores, glandular trichomes, secretory cavities, and stomata, are pivotal for the biosynthesis, storage and emission of floral volatiles (Effmert et al., 2006). Our SEM observation revealed a variety of epidermal structures on floral organs that may be associated with volatile emission. In petals, specialized stomatal structures with five subsidiary cells surrounding the guard cells, secretory cavities composed of 2–3 layers of distinctive epidermal cells, and volcano-like specialized epidermal cells occurring in some regions were observed. The co-occurrence of these structures on the petal epidermis supports petals as the major site of floral volatile emission. This spatial organization is also corroborated by the transcriptomic evidence pointing to petal-centred regulation of volatile biosynthetic pathways.

Nevertheless, bracts and sepals also possessed stomata and other surface modifications. The gene *ClLIS1* exhibited relatively high transcript abundance in sepals across S3 to S5, with its maximum expression observed in stamens at the senescent stage. This suggests that distinct floral organs contribute differentially to floral scent production and emission in a developmentally staged manner. It is therefore plausible that scent output in *C. lutchuensis* relies on the concerted action of diverse epidermal specializations distributed across multiple floral organs. Future work using histochemical staining, transmission electron microscopy, spatial transcriptomics and spatial metabolomics could clarify where volatile compounds are synthesized, stored, or released across floral tissues. Such approaches would help establish a more precise anatomical basis for the floral scent of this species.

### 4.4 Implications for fragrant camellia breeding and industrial utilization

In ornamental horticulture, it is desirable to combine floral scent with flower colour and morphology to create new camellia cultivars with superior ornamental performance and attractive scent (Fan et al., 2019). This study establishes a foundational framework for understanding floral scent biosynthesis and emission in *C. lutchuensis*. The identification of linalool as the dominant scent contributor, petals as the likely major emission site, and *ClLIS1* as a functional linalool synthase provides functionally grounded targets for molecular breeding. *ClLIS1* expression level or promoter activity could be developed as a candidate selection marker for fragrant camellia lines. The *ClLIS1* gene identified here can serve as a candidate gene for genetic engineering to enhance linalool emission and improve the floral scent profile of elite camellia cultivars. However, the final fragrance phenotype relies on precursor availability, secretory structures, and coordinated expression of multiple biosynthetic genes (Dudareva et al., 2004). Overexpression of a single *TPS* gene may not be sufficient to recapitulate the full scent blend of *C. lutchuensis*. Future breeding strategies should seek to stack *ClLIS1* with other key biosynthetic genes and retain the specialized petal epidermal structures required for efficient volatile emission. From an industrial perspective, the distinctive floral scent of *C. lutchuensis* holds potential for applications in perfumery, cosmetics, food, beverages, pharmaceuticals and wellness products. Knowledge of its key volatile components and the developmental stage of maximum emission can inform the optimal timing of flower harvesting and volatile extraction.

## 5. Conclusion

In the present study, we systematically characterized floral volatile profiles, scent-emitting epidermal structures, organ-specific transcriptomes, and the biological function of a linalool synthase gene *ClLIS1* in *C. lutchuensis*, a highly scented species within section *Theopsis* of the genus *Camellia*. Our results demonstrate that linalool is the core contributor to its characteristic floral scent, and *ClLIS1*, a plastid-localized terpene synthase, is responsible for linalool formation. Together with specialized epidermal structures on petal tissues, the spatiotemporal expression of *ClLIS1* orchestrates the dynamic emission of floral volatiles across flower development. These findings provide fundamental insights into the mechanisms of floral scent biosynthesis and emission in *C. lutchuensis* and offer valuable genetic resources for the breeding of fragrant camellia cultivars.

## Data availability

The raw RNA-seq data are deposited in National Genomics Data Center (https://ngdc.cncb.ac.cn) under BioProject accession No. PRJCA082332. The transcriptome datasets of Camellia lutchuensis have been deposited in https://zenodo.org/records/24910714.

## Acknowledgements

This research was supported by National Science Foundation of China (32271839) and Zhejiang Science and Technology Major Program on Agricultural New Variety Breeding (2021C02070-1-1). During the preparation of this manuscript, the author(s) used Qwen3.7-plus for the purposes of language polishing. The authors have reviewed and edited the output and take full responsibility for the content of this publication.

## Author contributions

H. Y. conceived the research objectives. C.W., Y.Z. and J. Z. performed gene expression and functional analyses of genes. C. W. and H. W. participated in sample preparation and data analyses of transcriptomic results. X. W. and C.W. performed bioinformatics analyses. C. W. and H. Y drafted the manuscript. All the authors approved the final draft for publication.

---

**Fig. S1.**
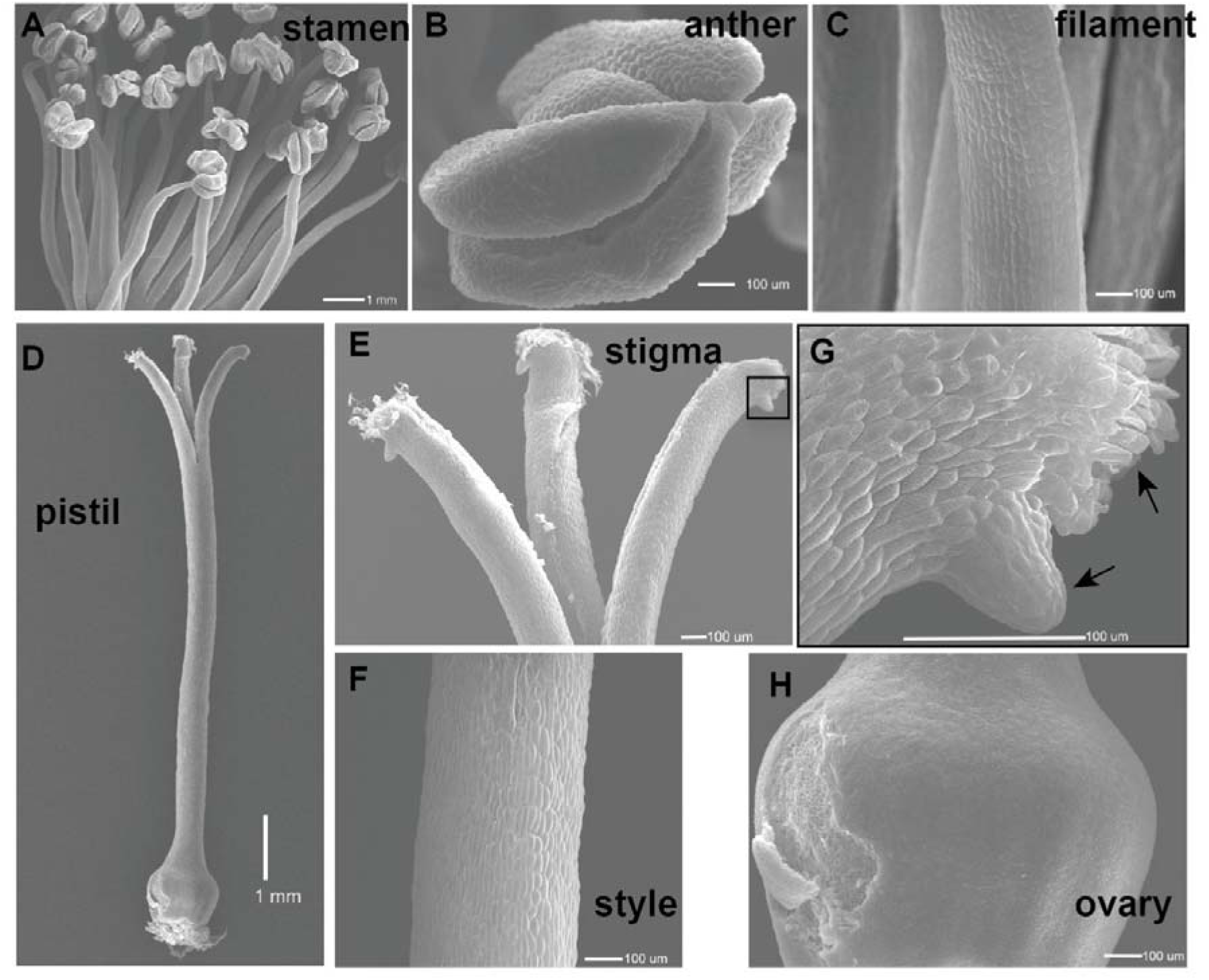
SEM analysis of reproductive organs of *C. lutchuensis.* (A) An overview of stage S2 stamen. Close-up view of anther (B) and filament (C).(D) An overview of an S2-stage pistil. The stigma is shown at higher magnification in (E); the boxed region is enlarged in (G) to reveal the protuberant tissues. The close-up view of style (F) and ovary (H).

